# DNA Methylation Changes in Peripheral Blood After Kidney Transplantation: Associations with Induction Regimen and Recipient Age

**DOI:** 10.64898/2026.12.24.776585

**Authors:** Tian Wang, Jia Wang, Ting Wang, Jinghuan Li

## Abstract

**Background:** Kidney recipients face higher long-term risks; we explored post-transplant DNA methylation changes in peripheral blood mononuclear cells (PBMCs).

**Methods:** Inspired by three epigenetic clock generations, we built GMVI (genome-wide variability), TMCI (transplant methylation change), and PEDI (paired epigenetic instability). Kidney, lung, and transcriptomic cohorts were analyzed. Cell composition principal component (PC1-5)-adjusted analyses included differential methylation, DMR, WGCNA, chromatin state, TFBS enrichment, DMR–RNA-seq cross-validation, and response modeling for two induction regimens (SIMULECT vs. ATG).

**Results:** TMCI rose post-transplant (Δ=13.75, p=3.95×10⁻ ⁸), stable after adjustment (r=0.89); GMVI unchanged; PEDI mean=0.0139 (73% positive). After PC1-5 adjustment, all 141 DMPs lost significance. The IL-2 receptor antagonist SIMULECT was linked to smaller TMCI rise (β=-16.66, p<0.001), while older age to larger rise (β=0.25, p=0.04). Multi-omics showed enrichment of the canonical inflammatory pathway TNF/NF-κ B, consistent in lung transplant (n=7). WGCNA: SIMULECT modules (turquoise/blue) enriched in telomere/signal; the lymphocyte-depleting antibody ATG module (brown) in metabolism/immune regulation. SLC4A1 formed a methylation-expression pair (ρ=-0.82, p=0.04). A SIMULECT response model (ΔTMCI, age, donor CMV) achieved AUC=0.96.

**Conclusions:** SIMULECT and ATG as two immunosuppressive regimens may associate with distinct epigenetic remodeling patterns; TMCI may be an exploratory post-transplant epigenetic index for PBMCs.

## 1. Introduction

Kidney transplantation is the treatment of choice for end-stage renal disease, yet long-term graft and patient survival remains limited by complications rooted in the interplay between chronic inflammation, immune dysregulation, and sustained immunosuppression — processes that leave molecular footprints in circulating immune cells.

Solid organ transplantation, while life-saving for patients with end-stage organ failure, imposes profound systemic stress on recipients. The post-transplant period is characterized by a complex interplay of surgical trauma, ischemia-reperfusion injury, allograft recognition, and sustained immunosuppressive therapy [1,2]. These factors collectively induce chronic inflammation and immune dysregulation, potentially leaving lasting molecular imprints on circulating immune cells. DNA methylation, an epigenetic mechanism responsive to environmental stimuli, serves as a stable and quantifiable marker of such biological perturbations [3,4]. Unlike the static genome, the methylome is dynamically remodeled by inflammatory signals, metabolic changes, and pharmacological interventions [5,6]. Emerging evidence indicates that immune cells from individuals under chronic inflammation exhibit distinct methylation signatures, often converging on NF-κB signaling and immune effector pathways. In the context of transplantation, several studies have reported methylation changes in graft tissue or peripheral blood cells following solid organ transplantation [7]. However, whether these changes reflect genuine intracellular epigenetic reprogramming or primarily result from shifts in immune cell composition remains unclear. Post-transplantation, particularly with depleting antibodies such as ATG, immune cell composition undergoes dramatic alterations, including T-cell depletion, monocyte activation, and granulocyte proportion changes [8]. Thus, accounting for cell composition confounding is essential in transplant-related epigenetic research [9]. Furthermore, whether transplantation-induced epigenetic changes are conserved across different organs and associated with clinical factors such as induction regimen and recipient age remains unknown. Although IL-2 receptor antagonists (e.g., SIMULECT) and ATG are both widely used to modulate acute rejection risk, they differ fundamentally in their mechanisms of action — IL-2 receptor blockade versus T-cell depletion — yet their differential impact on the host epigenome has not been systematically compared. We therefore hypothesized that these two induction regimens leave distinct epigenetic footprints in peripheral blood, and that the extent of these changes may vary with recipient age.

This study describes methylation pattern changes in PBMCs from public datasets before and after transplantation and evaluates their robustness after adjustment for cell composition proxies (first five PCs from PCA). The main objectives are to characterize pre-to-post transplantation methylation changes, compare the epigenetic effects of SIMULECT versus ATG, identify induction regimen-associated co-methylation modules and hub CpGs via WGCNA, perform chromatin state and transcription factor binding site enrichment analyses of DMRs, cross-validate DMRs with independent RNA-seq data to identify high-confidence regulatory pairs, screen key pathway-related genes, assess directional consistency in a small lung transplant cohort, and construct an exploratory SIMULECT efficacy prediction model based on epigenetic changes. GMVI, TMCI, and PEDI are heuristic aggregate indices; their linear rescaling to a 20–80 range is for numerical interpretability only and does not imply biological age meaning.

## 2. Materials and Methods

### 2.1. Study Design and Data Sources

This study employed a multi-cohort, cross-organ, longitudinal paired design integrating epigenomic and transcriptomic data from four independent public databases. All analyses complied with respective data-use policies.

(1)Epigenomic Discovery Cohort: Kidney Transplant Cohort Data Source: GEO GSE250535. Data Type: Genome-wide DNA methylation (Illumina MethylationEPIC). Samples: Paired pre-/post-transplant PBMCs from kidney transplant recipients. Purpose: Discovery cohort for identifying and quantifying transplantation-induced systemic epigenetic changes.
(2) Transcriptomic Validation Cohort: Independent Kidney Transplant Cohort Data Source: GEO GSE250426. Data Type: Whole-transcriptome RNA-seq. Samples: Paired PBMCs from a distinct set of kidney transplant recipients. Purpose: Independent validation at the transcriptional level of pathways identified in epigenetic analyses.
(3) Upstream Mechanism Cohort: In Vitro Complement Stimulation Experiment Data Source: GEO GSE115227. Data Type: Genome-wide DNA methylation (Illumina HumanMethylation450). Design: Human kidney cells, control vs. C5a-stimulated. Purpose: To explore whether complement activation (C5a) induces epigenetic changes resembling clinical observations.
(4) External Validation Cohort: Lung Transplant Cohort Data Source: GEO GSE253562. Data Type: Genome-wide DNA methylation (Illumina MethylationEPIC). Samples: Paired pre-/post-transplant PBMCs from lung transplant recipients. Purpose: External validation of whether epigenetic change patterns are conserved across organs. Data Availability All raw data are publicly available via GEO: Epigenetic data: GSE250535, GSE253562, GSE115227 Transcriptomic data: GSE250426

### 2.2. DNA Methylation Data Processing and Quality Control

Data reading and β-value calculation: For the kidney transplant cohort (GSE250535), the series matrix file was downloaded and the β-value matrix was extracted (122 samples × 37,379 CpG sites). The lung transplant cohort (GSE253562) was processed similarly, yielding a β-value matrix of 92 samples × 37,415 CpG sites. For the complement stimulation cohort (GSE115227), β-values were calculated using the formula β = methylated signal / (methylated signal + unmethylated signal + 100), resulting in a β-value matrix of 6 samples × 485,577 probes (HumanMethylation450 array) [10,11].

Sample selection and paired confirmation: Based on the presence of both pre- and post-transplant samples for the same patient ID, detection rate > 95%, and complete clinical information, 41 complete pre-/post-transplant pairs (82 samples) were selected for the kidney cohort and 7 pairs (14 samples) for the lung cohort.

Quality control and normalization: A unified quality control pipeline was applied to all methylation datasets: removal of CpG sites not detected in any sample; removal of samples with detection rate < 95%; sex verification via X-chromosome CpG methylation patterns; removal of CpG sites with zero variance (37,377 sites remaining for kidney data); and missing value imputation using column means.

### 2.3. Calculation of Multidimensional Epigenetic Metrics for Kidney Transplant Recipients

Existing epigenetic clocks rely on genome-wide CpG sites and could not be directly applied to the targeted methylation data used in this study. Inspired by the three generations of epigenetic clocks (first generation: genome-wide background variation; second generation: disease/exposure-related directional changes; third generation: intra-individual instability), we constructed three heuristic aggregate indices to assess post-transplant methylation changes from different perspectives:

(1) Global Methylation Variance Index (GMVI) [3, 12] GMVI quantifies genome-wide methylation variation. The 10,000 most variable CpG sites were selected from the preprocessed β-value matrix. PCA was performed on this subset, and the first principal component (PC1) score was extracted as a proxy for global variation. For interpretability, PC1 was linearly rescaled to a simulated age range of 20–80 years:

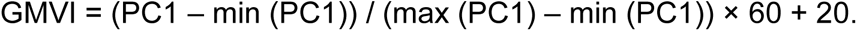
(2) Transplantation-associated Methylation Change Index (TMCI) [3, 13] TMCI captures transplant-specific methylation reprogramming. For each CpG site, a paired t-test compared pre- vs. post-transplant β-values (p < 0.05). The top 100 most significant sites were retained. For each sample, a direction-weighted average β-value was computed across these sites (weight = sign of the mean population-level change: +1 or –1). This weighted score was then linearly rescaled to the 20–80 range to generate TMCI.
(3) Paired Epigenetic Dynamical Instability (PEDI) [14] PEDI measures individual epigenetic “noise” induced by transplantation. For each patient, absolute methylation change (|Δβ|) was calculated for all shared CpG sites between paired samples. “Highly shared CpG” sites—defined as those with |Δβ| > 0 in ≥50% of patients—were selected. PEDI was calculated as the weighted average absolute change across these sites, with weights (wₖ) proportional to the fraction of patients sharing the change at site k:

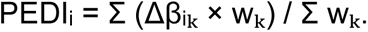

This score directly reflects the magnitude of epigenetic perturbation following transplant stress.
(4) Calculation of Age Acceleration Metrics For GMVI and TMCI (simulated age scales), epigenetic age acceleration (EAA) was derived. Linear regression models were fitted with chronological age as the predictor and GMVI or TMCI as the outcome. Model residuals (standardized as z-scores) represented accelerated aging relative to age-matched peers. PEDI, which directly quantifies transplant-induced dynamic change, was analyzed using raw scores without age correction.

### 2.4. Cell Composition Adjustment

To control for confounding by immune cell composition, we first attempted cell type deconvolution using EpiDISH, but the results were insufficiently robust due to limited overlap of common CpGs with the reference matrix. Therefore, we extracted the first five principal components (PC1–PC5, cumulative variance 43.9%) from the β-value matrix as proxies for cell-composition-related variation and included them as mandatory covariates in all regression models. The robustness of TMCI to cell composition adjustment was assessed by comparing pre- and post-adjustment values (Pearson r = 0.89).

### 2.5. Differential Analysis

#### 2.5.1. Differential Methylation Analysis

Differential methylation analysis was performed using the limma package on 41 paired samples. The model formula was [15]:

∼ Timepoint + Age + Sex + PC1 + PC2 + PC3 + PC4 + PC5 + (1|PatientID) (Significance threshold: FDR < 0.05, Effect size threshold: |Δβ| > 0.02). Sensitivity analysis: To evaluate the impact of cell composition on differential methylation results, we compared model outcomes with and without inclusion of cell composition PCs.

#### 2.5.2. Differential Methylated Region Analysis

Differential methylated regions were identified using a custom algorithm based on clustering of adjacent DMPs (distance ≤ 1000 bp) [16].

#### 2.5.3. Differential Expression Analysis

RNA-seq data from GSE250426 (37 paired samples) were analyzed using DESeq2. After filtering low-expression genes, 18,283 genes were retained for analysis. Selection thresholds: 1.FDR < 0.05, 2. |log₂FC| > 0.5 [17].

#### 2.5.4. Functional Enrichment Analysis

GO and KEGG pathway enrichment analyses were performed using clusterProfiler on the following gene sets [18]: 1. DMP-associated genes, 2. DMR-associated genes, 3. DEGs, 4. Genes overlapping between DMPs and DEGs (Enrichment threshold: FDR < 0.05 was considered significant.) Important note: Inflammatory pathways (e.g., TNF/NF-κB) are ubiquitously enriched in immune-related datasets; their enrichment alone does not demonstrate specific association with transplantation or epigenetic remodeling and should be interpreted as descriptive observations only.

### 2.6. Weighted Gene Co-methylation Network Analysis (WGCNA)

Network construction and module identification: From the pre-processed β-value matrix, the 5,000 most variable CpG sites were selected. Using the WGCNA package, a signed adjacency matrix was constructed with a soft-thresholding power of β = 6 (based on the scale-free topology criterion) and converted to a topological overlap matrix (TOM). Modules were identified using the dynamic tree cut algorithm (minimum module size = 30, deepSplit = 2) and merged at a height < 0.25. Sixteen modules were identified: turquoise (963), blue (787), brown (762), yellow (433), green (286), red (207), black (167), pink (65), magenta (62), purple (61), salmon (36), cyan (35), tan (38), greenyellow (38), midnightblue (33), and grey (1027, unclustered).

Module eigengenes and clinical associations: Module eigengenes (MEs) were calculated as the first principal component of each module. Pearson correlations were calculated between MEs and clinical variables (age, sex, induction regimen). To compare the effect of SIMULECT versus ATG on module eigengenes, ΔME = ME_post – ME_pre was calculated for each patient and two-sample t-tests were performed.

Hub CpG identification and annotation: Intramodular connectivity (kWithin) was calculated for each CpG, and the top 10 CpGs with the highest connectivity were identified as hub CpGs. Hub CpGs were mapped to neighboring genes for functional annotation.

Functional enrichment of modules: GO and KEGG enrichment analyses were performed on the three modules significantly associated with induction regimen (turquoise, blue, brown) to dissect the biological pathways potentially affected by SIMULECT versus ATG.

### 2.7. Chromatin State and Transcription Factor Analysis of DMRs

Chromatin state enrichment analysis: Using the Roadmap Epigenomics 15-state core chromatin model, we analyzed six immune cell types (CD4+ T, CD8+ T, B, NK, monocytes, whole blood). DMR coordinates were overlapped with chromatin state segments, the distribution percentage of each state was calculated, and enrichment significance was assessed using Fisher’s exact test. Transcription factor binding site enrichment analysis: The center of each DMR was extended by ±200 bp, and DNA sequences were obtained using BSgenome.Hsapiens.UCSC.hg19. A total of 633 human transcription factor position weight matrices were obtained from JASPAR2020. TFBS enrichment was calculated using Fisher’s exact test (FDR < 0.05).

### 2.8. DMR-RNA-seq Cross-validation and Multi-omics Analysis

DMR-gene mapping and cross-validation: The 19 DMRs were mapped to neighboring genes within ±50 kb of their centers, yielding 56 DMR-associated genes. This list was intersected with DEGs to identify candidate genes affected by both methylation and transcriptional changes. Methylation change (Δβ) and expression change (log₂FC) were calculated for each DMR and its corresponding gene, and directional consistency was assessed (hypermethylation in promoter regions is expected to suppress expression, i.e., negative correlation). Directionally consistent pairs were retained as high-confidence regulatory pairs, and Spearman correlation was used to assess the relationship between methylation and expression changes.

Multi-omics functional association analysis: Three levels of multi-omics feature sets were constructed for pathway enrichment analysis: Level 1 (all significant DEGs), Level 2 (DMR-paired DEGs), and Level 3 (directionally consistent and significantly correlated DEGs). Enrichment analysis focused on SASP, inflammatory pathways (NF-κB, TNF signaling), immune metabolism (glycolysis, oxidative phosphorylation, mTOR), and immune senescence (T-cell exhaustion, immune checkpoints).

Key pathway gene screening: Based on the literature, the following key pathway gene sets were defined and screened in the DEG results: SASP-related (IL6, IL1B, TNF, MMP1, MMP3, MMP9, CXCL8, CCL2, ICAM1, VCAM1); inflammatory pathways (NFKB1, RELA, STAT3, JAK2, TRAF6, MYD88, TLR4, NLRP3); immune metabolism (HK2, PKM2, LDHA, PDK1, MTOR, AKT1, PIK3CA, SLC2A1); and T-cell/immune senescence (CD3D, CD3E, CD4, CD8A, FOXP3, PDCD1, CTLA4, LAG3).

### 2.9. Exploratory Analyses

Lung transplant cohort validation: Due to the extremely small sample size (n = 7 pairs), the lung transplant cohort was designated as an exploratory validation set, with results used only to observe directional consistency trends. PEDI was calculated using kidney-derived high-frequency shared CpG sites and weights [19].

Complement stimulation analysis: Due to platform differences (450K array vs. targeted sequencing), only two C5a-responsive probes overlapped between the in vitro dataset and the clinical methylome. This analysis was severely underpowered and should be considered purely exploratory [20].

SIMULECT efficacy prediction model [21,22]: In 25 kidney transplant recipients receiving SIMULECT, patients were stratified into high-response (n = 12) and low-response (n = 13) groups based on the median ΔTMCI (9.62). A three-step screening process (correlation analysis, univariate logistic regression, LASSO regression) identified ΔTMCI, age, and donor CMV status as core predictors. A binary logistic regression model was constructed and evaluated using leave-one-out cross-validation (LOOCV). The model was converted into a 0–8 point risk scoring system, and an interactive online tool was developed at: https://tianwangwangwang.shinyapps.io/immuno-tool-2024/.

### 2.10. Statistical Analysis and Study Limitations

All statistical analyses were performed using R version 4.5.2 and Python 3.14. All tests were two-sided, and statistical significance was defined as α = 0.05. For all omics-wide analyses, multiple testing correction was performed using the Benjamini-Hochberg false discovery rate (FDR) method, with P < 0.05 considered significant.

Study limitations: (1) Lack of non-transplant control groups; (2) limited sample size (especially lung transplant cohort, n = 7 pairs; SIMULECT model, n = 25); (3) lack of detailed clinical information (maintenance immunosuppression regimens, clinical outcomes); (4) methylation and RNA data derived from different cohorts, precluding within-subject multi-omics integration; (5) heuristic index thresholds (TMCI, PEDI) lacking biological validation; (6) incomplete cell composition adjustment (PCA provides only partial adjustment); (7) linear rescaling of GMVI and TMCI to the 20–80 range is for interpretability only and does not represent validated epigenetic clocks; (8) lack of external validation (SIMULECT prediction model may be overfitted); and (9) inability to infer causality.

## 3. Results

### 3.1. Baseline Characteristics of the Study Cohorts

This study analyzed two independent solid organ transplant cohorts. The kidney transplant discovery cohort (GSE250535) comprised 41 paired pre- and post-transplant samples (82 samples) with complete targeted methylation data (37,379 CpG sites). Post-transplant samples were collected at 3 months post-surgery. The lung transplant exploratory cohort (GSE253562) included 7 paired samples (14 samples). Demographic and clinical characteristics are summarized in Table S1; cohorts were generally well-matched for age and sex. Induction therapy distribution was 61% SIMULECT (basiliximab) and 39% ATG (anti-thymocyte globulin). Detailed maintenance immunosuppression regimens (e.g., tacrolimus trough levels, mycophenolate mofetil dosage, steroid protocols) and post-transplant clinical events were unavailable in the public datasets, which is acknowledged as a study limitation.

### 3.2. Transplantation-Associated Methylation Pattern Changes in Kidney Transplant Recipients

Analysis of three epigenetic indices in 41 paired kidney transplant recipients revealed distinct, dimension-specific methylation changes (Figure 1). (1) Global Methylation Variability Index (GMVI) remained stable after transplantation (pre-Tx: 48.91 ± 8.16; post-Tx: 50.55 ± 12.15; Δ = 1.64, paired t-test p = 0.401, 95% CI: -3.78 to 3.78), indicating no systematic genome-wide drift in methylation variability. Of note, GMVI is a heuristic index; its linear rescaling to a 20–80 range is for interpretability only and does not represent a validated epigenetic clock. (2) Transplantation-associated Methylation Change Index (TMCI) increased significantly (pre-Tx: 34.88 ± 6.68; post-Tx: 48.63 ± 12.59; Δ = 13.75, 95% CI 10.04–17.46, paired t-test p = 3.95 × 10⁻⁹, Cohen’s d = 1.17). This index was constructed based on the 100 most significantly differentially methylated CpG sites (selection threshold p < 0.05 is heuristic), and its elevation reflects substantial post-transplant methylation pattern changes. TMCI was also linearly rescaled to a 20–80 range for interpretability only and does not imply biological age. (3) Paired Epigenetic Dynamical Instability (PEDI) averaged 0.0139 ± 0.0117 across all patients, with 73.2% (30/41) of recipients showing positive values, suggesting that transplantation universally induces measurable methylation instability (Figure S1). PEDI was constructed using heuristic thresholds (top 25% most variable CpG sites shared by ≥50% of patients) and should be interpreted cautiously.

**Figure 1.**
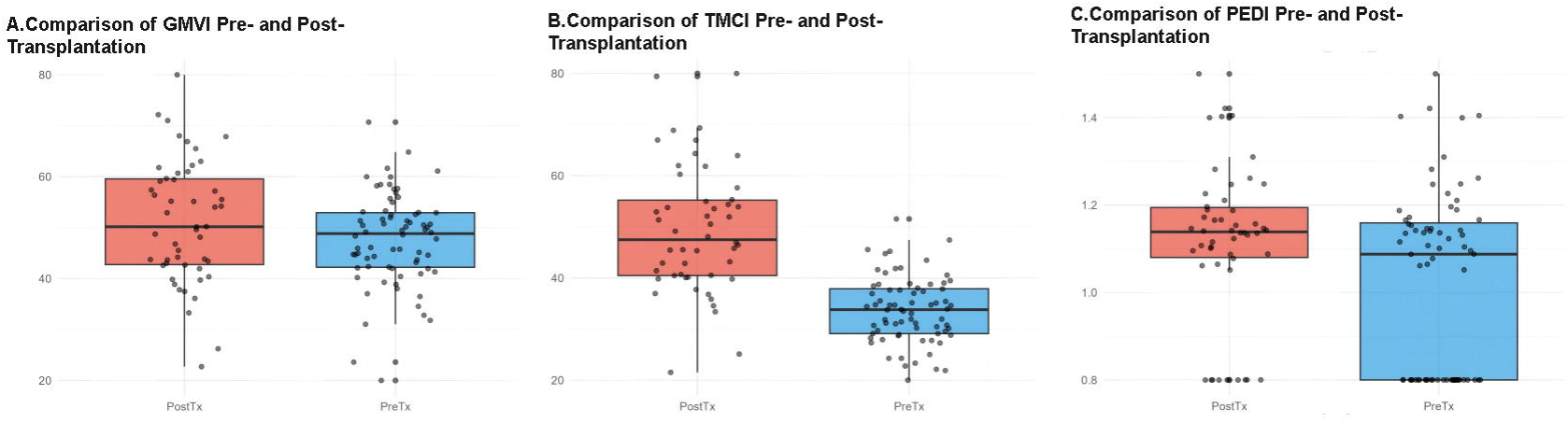
Schematic of Pre-versus Postoperative Changes in Three Epigenetic indicators. A. Comparison of GMVl Pre- and Post-Transplantation B. Comparison of TMCl Pre- and Post-Transplantation C. Comparison of PEDl Pre- and Post-Transplantation Legend: Boxplots show the distribution of each epigenetic metric before (Pre) and after (Post) transplantation. The box represents the interquartile range (IQR), the central line indicates the median, whiskers extend to 1.5× IQR, and points beyond whiskers are outliers. For each subpanel, the left box represents pre-transplantation and the right box represents post-transplantation.

Cell composition sensitivity analysis (Figure 2): To assess whether TMCI changes reflect methylation pattern alterations rather than shifts in immune cell composition, principal component analysis was performed on the methylation matrix, and the first five principal components were extracted as proxies for cellular composition. Cumulative variance explained was: PC1 22.8%, PC2 7.9%, PC3 6.8%, PC4 3.5%, PC5 2.9%, totaling 43.9%. After adjusting for these principal components in linear models, the association between ΔTMCI and age remained significant (β = 0.241, p = 0.041, 95% CI: 0.01–0.47), and the overall TMCI increase remained robust. The high correlation between unadjusted and adjusted ΔTMCI values (Pearson’s r = 0.89, p < 0.001, 95% CI: 0.80–0.94) indicates that TMCI values are relatively robust to PCA adjustment, providing methodological support for subsequent association analyses. However, this reflects only the mathematical stability of an aggregate index and does not imply capture of biologically independent signals.

**Figure 2.**
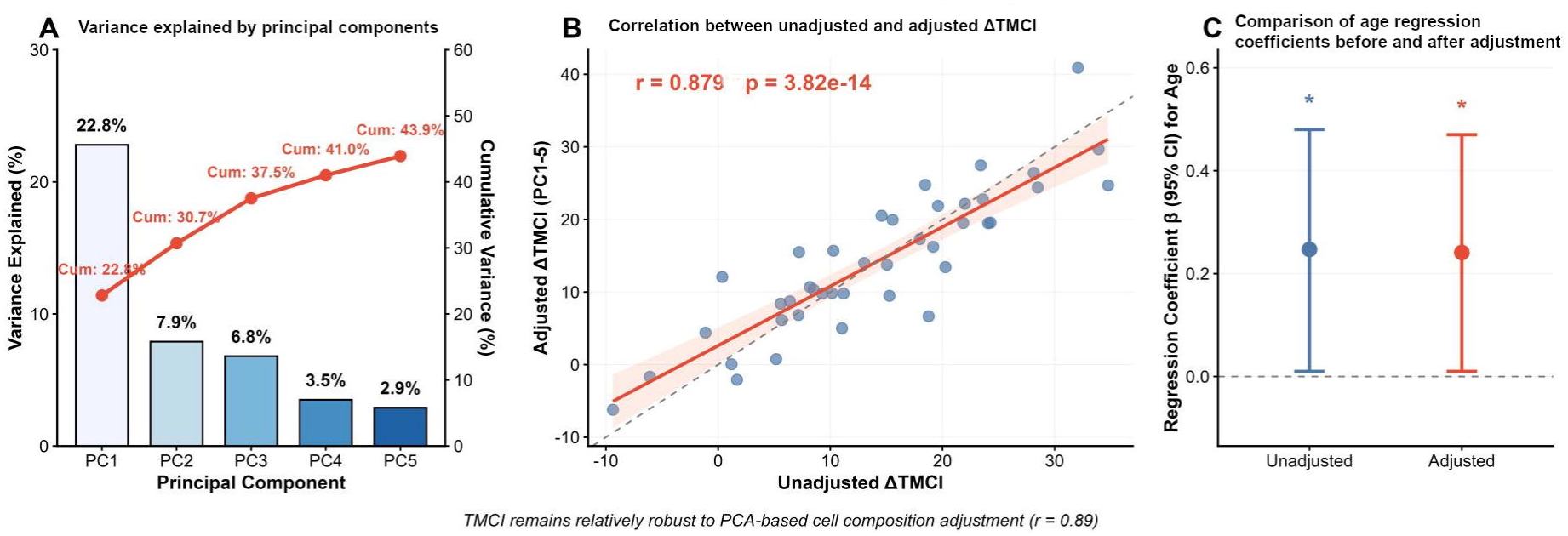
Cell composition sensitivity analysis. A. Variance explained by principal components B. Correlation between unadjusted and adjusted ΔTMCI C. Comparison of age regression coefficients before and after adjustment Legend: (A) Bar plot of principal component variance contributions. The y-axis shows the percentage of variance explained; cumulative variance percentages (CUM%) are annotated above each bar. The first five principal components together explain 43.9% of the total variance. (B) Scatter plot showing the correlation between unadjusted and cell-composition-adjusted ΔTMCI. The diagonal line indicates perfect agreement (r = 0.89). (C) Comparison of age regression coefficients before and after adjustment. Each point represents a coefficient with its 95% confidence interval (indicated by the upper and lower horizontal bars). The left point is the unadjusted coefficient; the right point is the adjusted coefficient (β = 0.241, p = 0.041).

### 3.3. Induction Regimen and Age Are Modulators of Epigenetic Damage

Multivariate regression analysis (Figure 3) showed that SIMULECT was associated with a significantly smaller increase in TMCI (β = -16.66, p < 0.001, 95% CI: -24.1 to -9.2; model adjusted R² = 0.494), while older age was associated with a larger increase in TMCI (β = 0.25, p = 0.04, 95% CI: 0.01– 0.48). No other clinical variables (race, CMV status, etc.) showed significant associations (all p > 0.05). Univariate analysis of PEDI showed an association with induction regimen (R² = 0.1036, p = 0.0402; β = -0.0352, 95% CI: -0.069 to -0.002), but no variable remained significant in the full multivariate model (overall p = 0.427).

**Figure 3.**
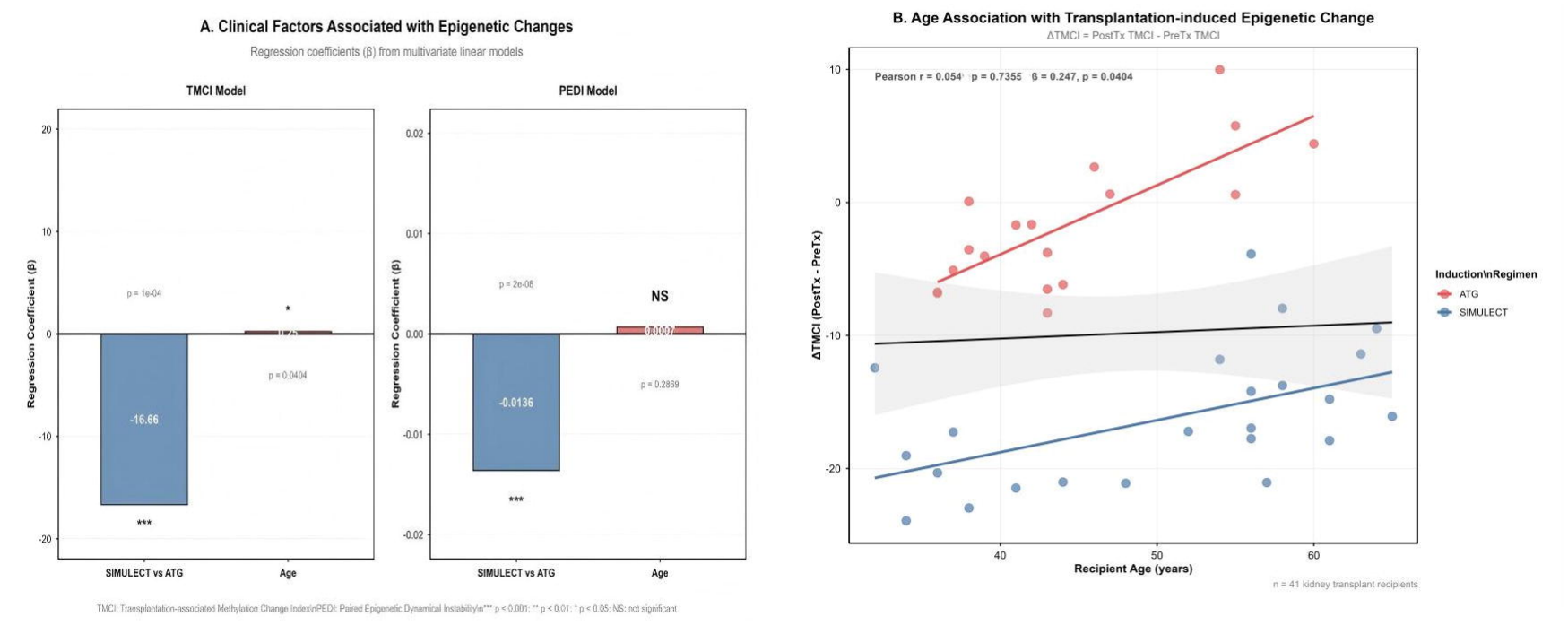
Age and SIMULECT are key modifiable factors for post-transplant epigenetic remodeling. A. Clinical Factors Associated with Epigenetic Changes. B. Age association with transplantation-induced epigenetic change Legends: (A) Bar plot of multivariate regression coefficients. The x-axis represents the variables; the y-axis represents the regression coefficient (β). Blue bar: SIMULECT (β = -16.66, p < 0.001); orange bar: age (β = 0.25, p = 0.04); NS indicates non-significant. β values are annotated above each bar. (B) Scatter plot and regression lines of age versus ΔTMCI. Blue points: SIMULECT group; orange points: ATG group.

In the exploratory lung transplant cohort (n = 7), TMCI showed a consistent increasing trend (pre-transplant: 40.15 ± 12.62; post-transplant: 47.23 ± 13.04; Δ = +13.89, p = 0.0377, Cohen’s d = 1.004), with 5/7 patients showing a positive change (Figure 4). PEDI calculated using kidney-derived CpG sites was 0.0072 ± 0.0157, directionally consistent with the kidney transplant cohort (0.0139 ± 0.0117).

**Figure 4.**
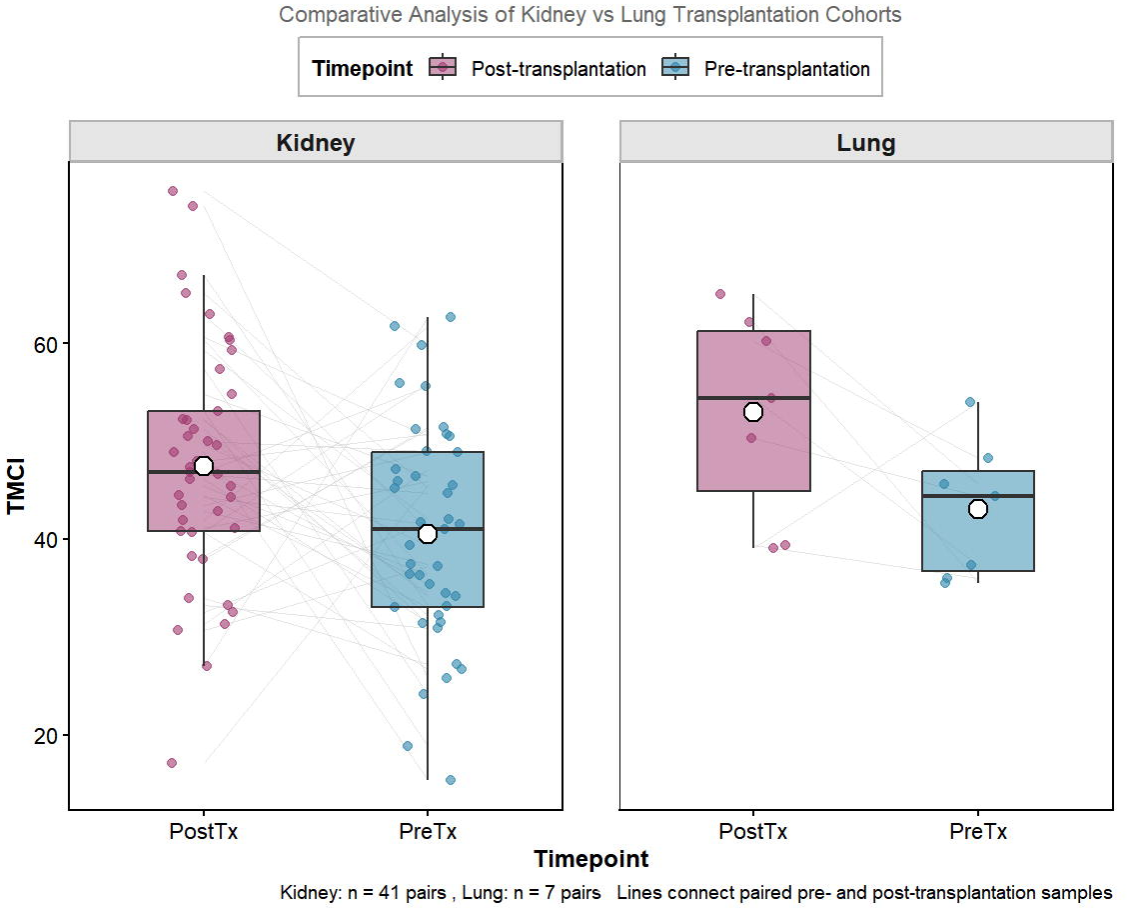
Transplant-associated Methylation Clock Index (TMCl) Changes. Legend: Boxplots show TMCI changes before (Pre) and after (Post) transplantation in the kidney transplant cohort (n=41 pairs) and the lung transplant cohort (n=7 pairs). TMCI significantly increased in the kidney cohort (Δ = 13.75, p = 3.95×10⁻⁹), with a consistent increasing trend in the lung cohort (Δ = +13.89, p = 0.0377). Boxes represent interquartile ranges (IQR); central lines indicate medians; whiskers extend to 1.5× IQR.

### 3.4. Multi-Omics Analysis Reveals Association Between Inflammatory Signaling and Methylation Pattern Changes

#### 3.4.1. Differential Methylation Analysis

Differential methylation analysis of pre- versus post-transplant kidney samples identified 141 differentially methylated positions (DMPs) in the unadjusted model (FDR < 0.05, |Δβ| > 0.02), comprising 122 hypermethylated and 19 hypomethylated sites (Figure S2A). These DMPs clustered into 19 differentially methylated regions (DMRs) encompassing 70 CpG sites (mean 3.7 sites per DMR) (Figure S2B). Genes associated with these DMRs were enriched in KEGG and GO pathways (Figures S2C/D), with a prominent DMR within the TNFRSF1B gene showing the most pronounced change, suggesting this locus may warrant further investigation.

Key sensitivity analysis: After adjusting for cell composition principal components (PC1–PC5), all 141 DMPs became non-significant (adjusted p > 0.05; Figure S2E), with the minimum adjusted p-value being 0.17. This indicates that the observed differential methylation signals are largely driven by shifts in immune cell composition rather than intracellular changes at the individual CpG level. Of note, the aggregate index TMCI remained relatively robust to cell composition adjustment (pre- vs. post-adjustment correlation r = 0.89). However, this reflects only the mathematical stability of an aggregate measure and does not imply capture of biologically independent signals. The divergent behavior of individual DMPs versus the aggregate index after adjustment underscores the necessity of accounting for cell composition confounding in transplant methylation studies: failure to adjust for cell composition may misinterpret changes in immune cell proportions as intracellular epigenetic reprogramming.

#### 3.4.2. Independent Transcriptomic Validation

Transcriptomic analysis of an independent kidney transplant cohort (37 patients, 74 samples) identified 4,473 differentially expressed genes (FDR < 0.05, |log₂FC| > 0.5), with 2,296 upregulated and 2,177 downregulated genes (Figure S3A). Enrichment analysis showed that downregulated genes were significantly enriched in innate immune and inflammatory pathways (Figure S3B), while upregulated genes were enriched in metabolic and biosynthetic processes (Figure S3C), consistent with methylome findings and providing independent transcriptomic evidence for post-transplant inflammatory activation. Cross-omics comparison revealed partial KEGG pathway overlap: TNF signaling and alcoholic liver disease were significantly enriched in both datasets (50% concordance, 2/4 pathways). However, methylation and RNA-seq data were derived from different patient cohorts, making these ecological comparisons at the cohort level rather than within-subject associations; thus, direct regulatory relationships cannot be inferred. Integrative analysis identified seven hub genes showing coordinated patterns across omics layers: DNAH10, P2RY1, DGKG, KIAA0513, TECPR2, SYNGR3, and TLR4. Among these, TLR4 and P2RY1 exhibited consistent alterations, with TLR4—a key innate immunity receptor—showing coordinated methylation-expression changes aligning with observed inflammatory pathway activation. These genes warrant further investigation. Based on the integrated multi-omics findings, we propose a working model summarizing the proposed mechanism of transplantation-driven epigenetic aging acceleration (Figure S4).

### 3.5. WGCNA co-methylation network analysis results

Weighted gene co-methylation network analysis (WGCNA) was performed on 5,000 highly variable CpG sites, identifying 16 co-methylation modules (including the grey unclustered module). The correspondence between module eigengene (ME) numbers and module colors is as follows: ME1 corresponds to turquoise, ME2 to blue, ME3 to brown, ME4 to yellow, ME5 to green, ME6 to red, ME7 to black, ME8 to pink, ME9 to magenta, ME10 to purple, ME11 to greenyellow, ME12 to tan, ME13 to salmon, ME14 to cyan, ME15 to midnightblue, and ME0 to grey (unclustered CpGs). The CpG counts for each module are: turquoise (963), blue (787), brown (762), yellow (433), green (286), red (207), black (167), pink (65), magenta (62), purple (61), salmon (36), cyan (35), tan (38), greenyellow (38), midnightblue (33), and grey (1027).

Correlation analysis between module eigengenes and clinical variables revealed that three modules (turquoise, blue, and brown) were significantly associated with the induction regimen (SIMULECT vs. ATG). To compare the effect of SIMULECT versus ATG on module eigengenes, we calculated ΔME (ME_post – ME_pre) for each patient. The turquoise and blue modules showed significantly higher ΔME in the SIMULECT group than in the ATG group (turquoise: t = 6.484, p = 1.81×10⁻⁷; blue: t = 4.235, p = 1.52×10⁻⁴), while the brown module showed higher ΔME in the ATG group (t = -5.132, p = 1.03×10⁻⁵; Figure S5).

Hub CpG analysis revealed that turquoise module hub CpGs were located on chromosomes 5 and 11 (connectivity 721–727) and annotated to TERT (telomerase), KMT2A (histone methyltransferase), and FYB1 (T-cell signaling); blue module hub CpGs were located on chromosome 19 (connectivity 578–588) and annotated to SIPA1L3 (Rap GTPase signaling) and PHACTR2 (phosphatase regulation); brown module hub CpGs were located on chromosome 22 (connectivity 531–540) and annotated to MICALL1 (membrane trafficking), FTO (RNA demethylase), and HCG20 (HLA complex).

GO and KEGG enrichment analyses were performed on the genes of the turquoise, blue, and brown modules. The turquoise module was enriched in telomere maintenance (p = 0.025) and epigenetic regulation pathways; the blue module was enriched in cell signal transduction pathways; the brown module was enriched in metabolic and immune regulation pathways.

### 3.6. Chromatin state distribution and methylation change characteristics of DMRs

To characterize the regulatory landscape of the 19 DMRs, we performed chromatin state enrichment analysis across six immune cell types. DMRs were predominantly located in quiescent regions (Quies), ranging from 41% to 71% across cell types. CD8+ T cells exhibited a unique pattern, with DMRs significantly enriched in weakly repressed PolyComb regions (ReprPCWk, 35.3%), whereas this state accounted for less than 12% in other cell types (Figure S6A). TFBS enrichment analysis revealed no significantly enriched transcription factors (FDR > 0.05).

Heatmaps of DMR methylation showed clear separation of pre- and post-transplantation samples (Figure S6B). The average DMR methylation heatmap further confirmed that some DMRs exhibited hypermethylation while others showed hypomethylation after transplantation, indicating a heterogeneous response to transplant stress (Figure S6C).

### 3.7. Association of DMRs with transcriptome and key pathway genes

The 19 DMRs were mapped to neighboring genes within ±50 kb of their centers, yielding 56 DMR-associated genes. The expression patterns of these genes before and after transplantation are shown in Figure S7A, and their differential expression fold changes are shown in Figure S7B. After intersecting with DEGs, SLC4A1 showed directional consistency: increased DMR methylation (Δβ = +0.039) was associated with decreased gene expression (log₂FC = -1.726, padj = 1.73×10⁻⁴), forming a high-confidence regulatory pair (Spearman ρ = -0.82, p = 0.04; Figure S7C). LINC01907 was also significantly differentially expressed (log₂FC = +2.140, padj = 5.95×10⁻¹⁴), but its methylation change (Δβ = +0.026) was directionally inconsistent with its expression change.

Further screening of DEGs for inflammation, immune metabolism, and T-cell-related genes identified six key genes: JAK2 (+1.230, 2.92×10⁻⁹), MMP9 (+2.275, 1.24×10⁻²¹), CCL2 (-1.288, 0.021), IL6 (-1.384, 1.34×10⁻⁵), CTLA4 (-1.846, 7.77×10⁻²⁰), and CXCL8 (-1.598, 2.30×10⁻⁶), involved in inflammatory signaling, chemokine activity, and immune checkpoint regulation.

### 3.8. Exploratory Analysis of Complement Activation Signature

Due to platform differences between the in vitro dataset (450K array) and the clinical cohort (targeted sequencing), only 2 of 292 C5a-responsive probes (0.7%) overlapped with the clinical methylome. Patient-level complement enrichment scores calculated from these two probes showed no significant correlation with TMCI (r = -0.271, p = 0.086, 95% CI: -0.53 to 0.04) or PEDI (r = -0.006, p = 0.972, 95% CI: -0.31 to 0.30). Between-group comparisons of high versus low complement score groups revealed no significant differences in TMCI or PEDI (all p > 0.05). Given the extremely limited probe overlap (only 2 probes), this analysis was severely underpowered.

### 3.9. Exploratory Development of a SIMULECT Efficacy Prediction Model

As an exploratory analysis, a preliminary prediction model was developed in 25 kidney transplant recipients receiving SIMULECT. Patients were stratified into high-response (n = 12) and low-response (n = 13) groups based on the median ΔTMCI (9.62) (Figure S8). Feature selection (correlation analysis, univariate logistic regression, LASSO regression) consistently identified ΔTMCI, age, and donor CMV positivity as candidate predictors. A logistic regression model incorporating these three variables achieved 96% accuracy in leave-one-out cross-validation (AUC = 0.96, 95% CI: 0.88–1.00), outperforming a full model with 12 variables (accuracy 64%, AUC = 0.70, 95% CI: 0.48–0.92). The model was converted into a 0–8 point risk scoring system. In this discovery cohort, 90% of patients with scores ≥6 (n = 10) were high responders, compared to only 10% of patients with scores ≤3 (n = 10). An interactive version is available for exploratory purposes at: https://tianwangwangwang.shinyapps.io/immuno-tool-2024/(If the page does not load immediately, please wait a moment and refresh.)

## 4. Discussion

This study characterized multidimensional changes in PBMC methylation following kidney transplantation. We observed a significant increase in TMCI, whereas all 141 DMPs lost significance after cell composition adjustment. SIMULECT was associated with a smaller TMCI increase, while older age was associated with a larger increase. Enrichment of TNF/NF-κB pathways was observed across multi-omics layers. WGCNA revealed distinct functional enrichment profiles for SIMULECT-associated and ATG-associated modules. SLC4A1 formed a high-confidence methylation-expression regulatory pair. Directionally consistent trends were observed in an exploratory lung transplant cohort. Additionally, we developed a preliminary SIMULECT response prediction model. It should be emphasized that all findings are correlational and require cautious interpretation.

A notable methodological finding is that all 141 DMPs became non-significant after adjusting for cell composition. This suggests that without such adjustment, peripheral blood methylation studies risk misinterpreting shifts in immune cell proportions (e.g., ATG-induced lymphocyte depletion) as genuine epigenetic changes [8,9]. In contrast, TMCI remained relatively robust to cell composition adjustment (r = 0.89). TMCI is an aggregate index constructed from the most significantly differentially methylated sites before and after transplantation, incorporating directionally weighted information from multiple CpGs. It may reflect the overall intensity of transplantation-induced directional methylation reprogramming. However, the robustness of TMCI should be understood as statistical stability rather than biological specificity [23]. Future studies should employ reference-based deconvolution methods (e.g., CIBERSORTx, EpiDISH) or single-cell approaches for more precise cell composition adjustment.

Multi-omics analysis revealed enrichment of TNF/NF-κB pathways in both methylation and transcriptomic datasets, with coordinated changes observed for TLR4 and P2RY1 across omics layers [7]. However, it should be noted that inflammatory pathways are ubiquitously enriched in immune-related datasets, and their presence alone does not demonstrate a transplantation-specific association. The complete loss of DMP significance after adjustment suggests that the observed inflammatory enrichment may partially reflect cell composition rather than intracellular reprogramming. Establishing causality will require single-cell validation and functional experiments (e.g., TNF-α stimulation, NF-κB inhibition) [23].

SIMULECT was associated with a smaller TMCI increase (β = -16.66, p < 0.001), whereas older age was associated with a larger increase (β = 0.25, p = 0.04). WGCNA further revealed that the SIMULECT-associated turquoise and blue modules were enriched in telomere maintenance (p = 0.025) and cell signal transduction pathways, while the ATG-associated brown module was enriched in metabolic and immune regulation pathways. These findings suggest that SIMULECT and ATG may influence post-transplant epigenetic status through distinct molecular pathways. SIMULECT (an IL-2 receptor antagonist) induces relatively modest immune perturbation, whereas ATG (a lymphocyte-depleting agent) triggers more profound immune reconstitution. The association with age is consistent with known age-related methylation changes [6,13]. A prediction model incorporating ΔTMCI, age, and donor CMV status achieved an AUC of 0.96 in internal cross-validation and was developed into an online tool, providing an exploratory reference for identifying SIMULECT responders; however, its generalizability requires external validation.

The directionally consistent trends observed in the lung transplant cohort (n = 7) suggest that the observed epigenetic alterations may not be kidney-specific but rather a common phenomenon across solid organ transplantation. Nevertheless, the very small sample size, the use of kidney-derived CpG weights without independent rediscovery, and the low statistical power preclude definitive conclusions.

This study has several limitations, including small sample sizes, the lack of non-transplant control groups, and incomplete clinical information. TMCI, GMVI, and PEDI are heuristic aggregate indices; their thresholds have not been validated in independent cohorts, and the linear rescaling of GMVI and TMCI to the 20– 80 range is for numerical interpretability only and does not represent biological age. All findings are correlational and not yet ready for clinical application. Nonetheless, as an exploratory study, we have established the necessity of cell composition adjustment, described a potential epigenetic metric (TMCI) and its associations with induction regimen and age, identified enriched inflammatory pathways, and developed a preliminary prediction model and online tool. Future large-scale prospective cohort studies are needed to validate the robustness of these findings, employ reference-based deconvolution for precise cell composition adjustment, explore causality through functional experiments, and ultimately assess whether these findings have clinical translational value [24].

## 5. Conclusion

This study suggests that individual CpG methylation differences after transplantation are largely driven by changes in immune cell composition, as all became non-significant after adjusting for cellular heterogeneity. In contrast, the aggregate index TMCI remained relatively robust to cell composition adjustment and may reflect the overall intensity of transplantation-induced directional methylation reprogramming. Using this index, we found that SIMULECT was associated with a smaller TMCI increase, whereas older age was associated with a larger increase. A preliminary SIMULECT response prediction model (AUC = 0.96) was also developed. All findings are correlational and require further validation. The primary contributions of this study are to highlight the importance of cell composition adjustment in transplant methylation research and to propose TMCI as an exploratory aggregate index for describing post-transplant epigenetic alterations.

## Declarations

### Ethical approval

This study exclusively utilized de-identified, publicly available datasets from the Gene Expression Omnibus (GEO) repository (accession numbers: GSE250535, GSE250426, GSE253562, GSE115227). All original studies contributing to these datasets were conducted in accordance with the principles of the Declaration of Helsinki and obtained appropriate ethical approval and participant informed consent, as documented in their respective primary publications. No new human participants or animals were involved in the current secondary analysis. Therefore, separate ethical approval for this study was not required.

### Informed consent to participate

Informed consent was obtained from all participants in the original studies, as documented in their respective primary publications. No additional informed consent was required for this secondary analysis of de-identified public data.

### Competing interests

The authors declare no competing interests.

## Data Availability Statement

All data analyzed in this study are publicly available from the Gene Expression

Omnibus (GEO) database under the following accession numbers:

Epigenomic data (kidney transplant cohort): GSE250535

Transcriptomic data (kidney transplant cohort): GSE250426

Epigenomic data (lung transplant cohort): GSE253562

In vitro complement stimulation data: GSE115227

The web links for each dataset are provided in the Materials and Methods section. All original code used for data processing, statistical analysis, and model construction is available from the corresponding author upon reasonable request.

The interactive clinical prediction tool (“Immuno-Tool”) is publicly accessible at: https://tianwangwangwang.shinyapps.io/immuno-tool-2024

## Funding acknowledgement

The authors received no financial support for the research, authorship, and/or publication of this article.

## Author contributions

Conceptualization: Tian Wang.

Formal analysis: Ting Wang.

Methodology: Jia Wang, Tian Wang.

Visualization: Tian Wang, Jinghuan Li.

Writing – Original Draft Preparation: Tian Wang, Jia Wang, Ting Wang.

Writing – Review & Editing Tian Wang, Jia Wang, Ting Wang, Jinghuan Li.

## Acknowledgements

We sincerely thank all participants in the kidney and lung transplant cohorts whose contributions made this study possible. We are grateful to the National Center for Biotechnology Information (NCBI) Gene Expression Omnibus (GEO) for providing open access to the datasets used in this analysis. We also extend our appreciation to the developers of the R packages and bioinformatics tools that facilitated this work. Special thanks to our colleagues for their insightful discussions and technical support. The interactive clinical decision support tool developed in this study is publicly available at: https://tianwangwangwang.shinyapps.io/immuno-tool-2024.

## Organ Source and Donor Ethics Statement

This study analyzes genomic data from public kidney (GSE250535) and lung (GSE253562) transplant cohorts. The original sample collection was conducted at UCLA and UCSF under approval of their Institutional Review Boards, as described above.

Based on the ethical oversight documented in the primary studies and institutional standards, we affirm that all organs were procured in accordance with international ethical guidelines, including the Declaration of Istanbul. No organs originated from executed prisoners, and all donations were preceded by informed consent or authorization from donors or next of kin, consistent with applicable policies.

As a secondary analysis of de-identified data, this study involved no direct contact with donors or recipients.

---

**Figure S1. Construction and Clinical Implications of the Paired Epigenetic Dynamical Instability (PEDI) Score**

A. Patient-sharing profile of high-variance CpGs

B. Patients sorted by PEDI value

C. Volcano plot of differential methylation for PEDl-associated CpG sites

D. Methylation Patterns of Shared CpG Sites in Kidney Transplantation Legends: (A) Patient-sharing profile of high-variance CpGs. The x-axis shows the number of patients with methylation change; the y-axis shows CpG sites ranked by sharing frequency. (B) Volcano plot of differential methylation for PEDI-associated CpG sites. The x-axis shows methylation difference (Δβ); the y-axis shows -log₁₀(p-value). Red points indicate significantly different sites. (C) Patient distribution ranked by PEDI value. The x-axis shows patients (ordered by increasing PEDI value); the y-axis shows PEDI value. (D) Methylation pattern heatmap of shared CpG sites in kidney transplantation. Rows are patients (ordered by PEDI value); columns are CpG sites (ordered by sharing frequency); colors indicate methylation levels (blue: low methylation; red: high methylation).

**Figure S2. Genome-wide DNA methylation remodeling and pathway enrichment after kidney transplantation**

A. Differential Methylation Analysis

B. DMR Methylation Patterns in Kidney Transplantation

C. KEGG Pathway Enrichment Analysis

D. Gene Ontology (GO) Enrichment Analysis

E. Differential Methylation Analysis After Cell Composition Adjustment Legends: (A) Volcano plot of differential methylation analysis. The x-axis shows -log₁₀(p-value); the y-axis shows methylation difference (Δβ). Orange-red indicates hypermethylation (Δβ > 0); orange-yellow indicates moderate change; yellow indicates hypomethylation (Δβ < 0). (B) Heatmap of DMR methylation patterns in kidney transplantation. Columns represent patients (ordered by time point); rows represent DMR regions. Orange-red indicates hypermethylation; yellow indicates hypomethylation. (C) Bubble plot of KEGG pathway enrichment analysis. The y-axis shows pathway names; the x-axis shows the gene ratio; point size indicates the number of enriched genes; point color indicates enrichment significance (p-value). (D) Bar plot of GO biological process enrichment analysis. The y-axis shows GO terms; the x-axis shows enrichment score; color indicates significance (p-value). (E) Volcano plot of differential methylation analysis after cell composition adjustment. After adjusting for cell composition principal components, all DMPs became non-significant (minimum adjusted p = 0.17).

**Figure S3. Independent transcriptomic validation of post-transplant inflammatory activation.**

A. Volcano plot of differentially expressed genes.

B. GO enrichment bubble plot for downregulated genes

C. GO enrichment bubble plot for upregulated genes

Legends: (A) Volcano plot of differentially expressed genes. The x-axis shows log₂ fold change; the y-axis shows -log₁₀(p-value). Red points: upregulated genes; blue points: downregulated genes; gray points: non-significant genes. (B) Bubble plot of GO enrichment for downregulated genes. The y-axis shows GO biological process terms; the x-axis shows the gene ratio; point size indicates the number of enriched genes; point color indicates enrichment significance (p-value). (C) Bubble plot of GO enrichment for upregulated genes (same layout as B).

**Figure S4. Mechanism of Solid Organ Transplantation-Driven Systemic Epigenetic Aging Acceleration Via the Inflammation-Aging Axis and Clinical Modulation**

**Figure S5. Module eigengene changes (ΔME) in SIMULECT vs. ATG groups.**

Legend: Boxplots show ΔME (post-transplant minus pre-transplant) for turquoise (ME1), blue (ME2), and brown (ME3) modules. SIMULECT induced significantly higher ΔME in turquoise and blue modules, while ATG induced higher ΔME in the brown module.

**Figure S6. Chromatin state distribution and methylation change characteristics of DMRs.**

A. Stacked bar plot of chromatin state distribution – Shows the distribution of DMRs across six immune cell types.

B. Heatmap of all CpG methylation within DMRs – Shows methylation levels of all CpG sites within each DMR before and after transplantation.

C. Heatmap of average DMR methylation – Shows changes in the average methylation value of each DMR before and after transplantation.

Legends: (A) Stacked bar plot showing the distribution of DMRs across six immune cell types (CD4+ T, CD8+ T, B, NK, monocytes, whole blood). Different colors represent different chromatin states (e.g., Quies, ReprPCWk, etc.). (B) Heatmap showing methylation levels of all CpG sites within each DMR. Rows represent DMR regions; columns represent patients (ordered by pre- and post-transplantation). Colors range from blue (low methylation) to yellow (high methylation). (C) Heatmap showing the average methylation value of each DMR. Rows represent DMR regions; columns represent patients (ordered by pre- and post-transplantation). Color scheme is the same as in (B).

**Figure S7. Expression changes of DMR-associated genes and methylation-expression correlation.**

A. Heatmap of DMR gene expression

B. Bar plot of DMR gene log₂FC

C. Scatter plot of methylation-expression correlation

Legends: (A) Heatmap of DMR gene expression. Rows represent DMR-associated genes; columns represent patients (ordered by pre- and post-transplantation). Red indicates high expression; blue indicates low expression. (B) Bar plot of DMR gene log₂FC. Orange bars indicate upregulation; blue bars indicate downregulation; specific log₂FC values are annotated above each bar. (C) Scatter plot of SLC4A1 methylation change (Δβ) versus expression change (log₂FC). Blue points represent the SIMULECT group; orange points represent the ATG group. The regression line shows a negative correlation trend (Spearman ρ = -0.82, p = 0.04).

**Figure S8. SIMULECT Prediction Model Performance Validation**

B. ROC Curve -Simplified Prediction Model

C. Risk Score vs. Clinical Response Rate

D. Feature Importance in Simplified Model

Legends: (A) ROC curve of the simplified prediction model; AUC = 0.96 (95% CI: 0.88–1.00). (B) Risk score versus clinical response rate; the x-axis shows the risk score (0–8 points); the y-axis shows the high response rate (%). Higher scores were associated with higher response rates. (C) Feature importance ranking in the simplified model; the y-axis shows the features (ΔTMCI, age, donor CMV status); the x-axis shows the feature importance score.

## Notes

### Competing Interest Statement

The authors have declared no competing interest.

