## Supplementary figures and images for "DNA Methylation Changes in Peripheral Blood After Kidney Transplantation: Associations with Induction Regimen and Recipient Age"

### Figure S1

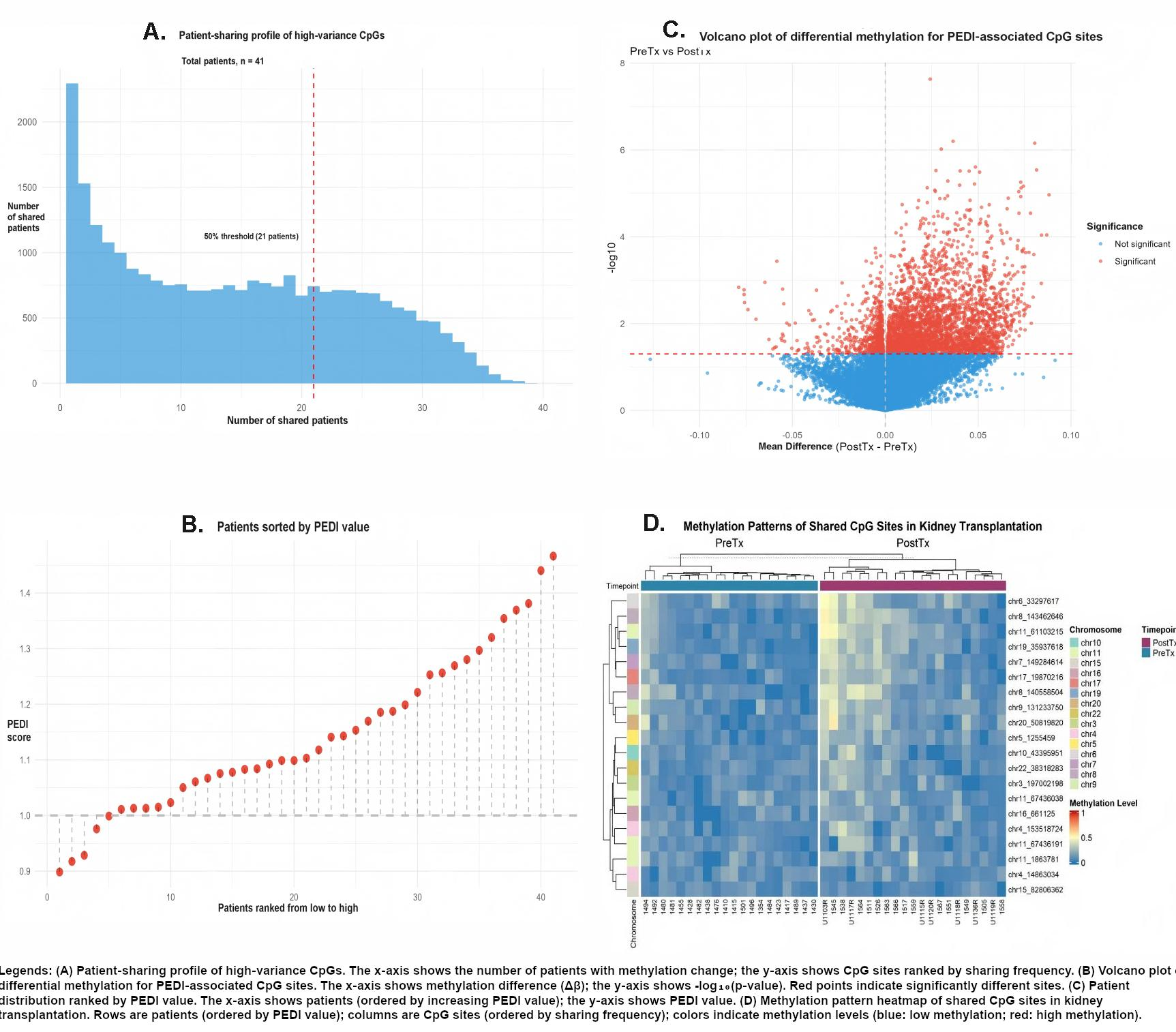

### Figure S2

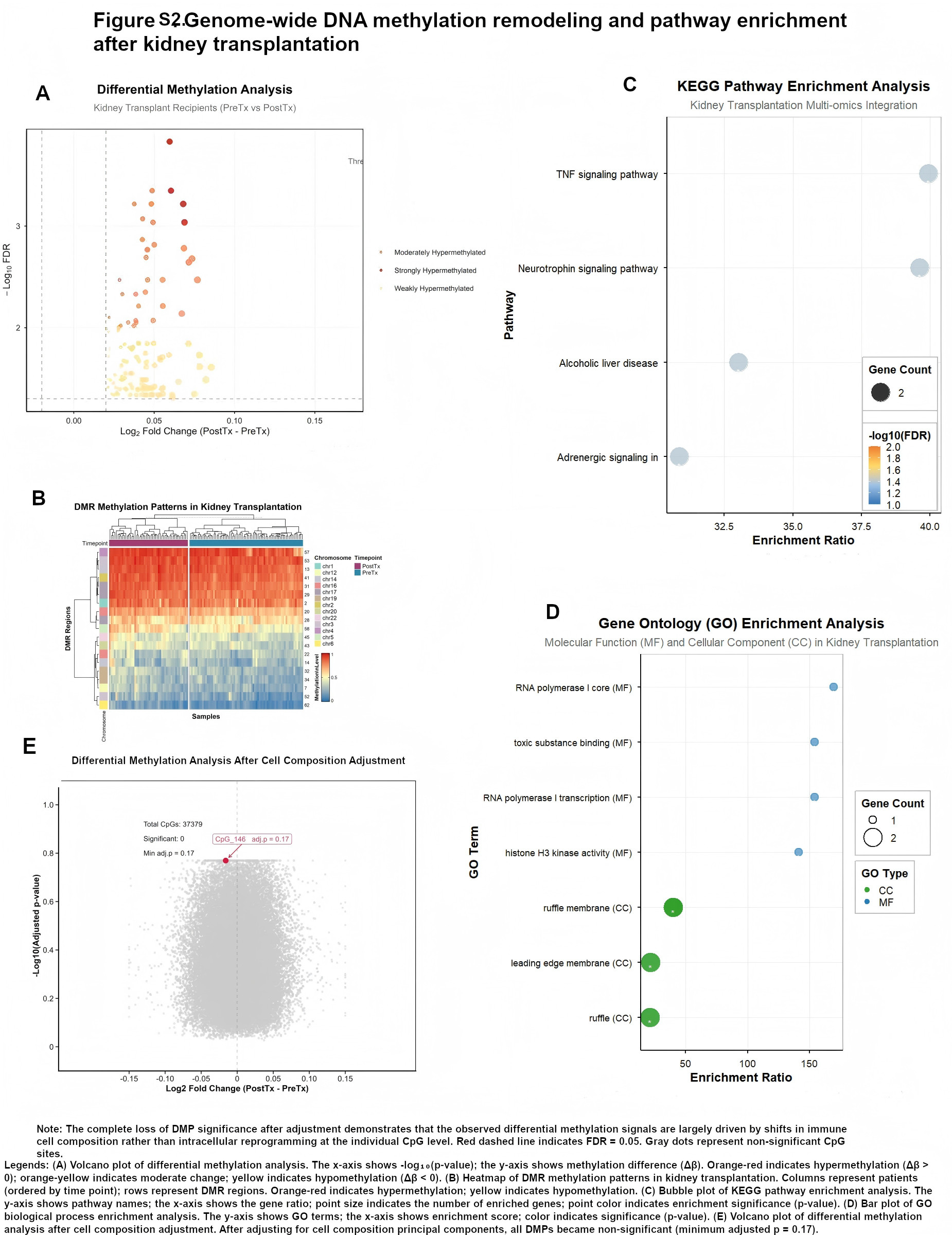

### Figure S3

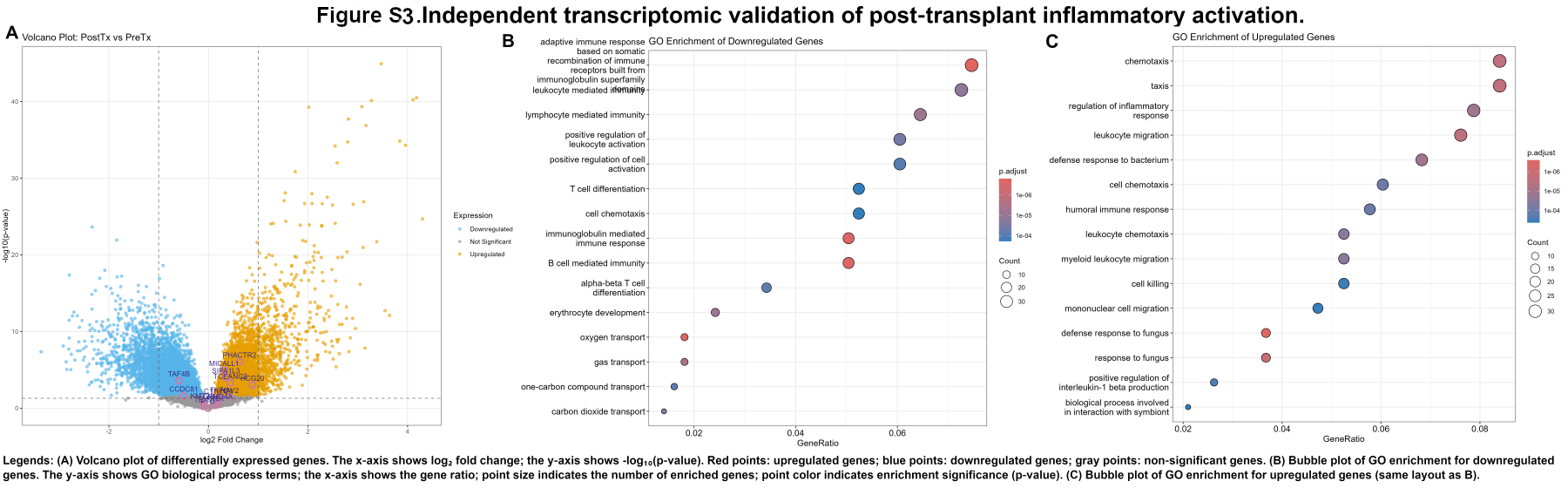

### Figure S4

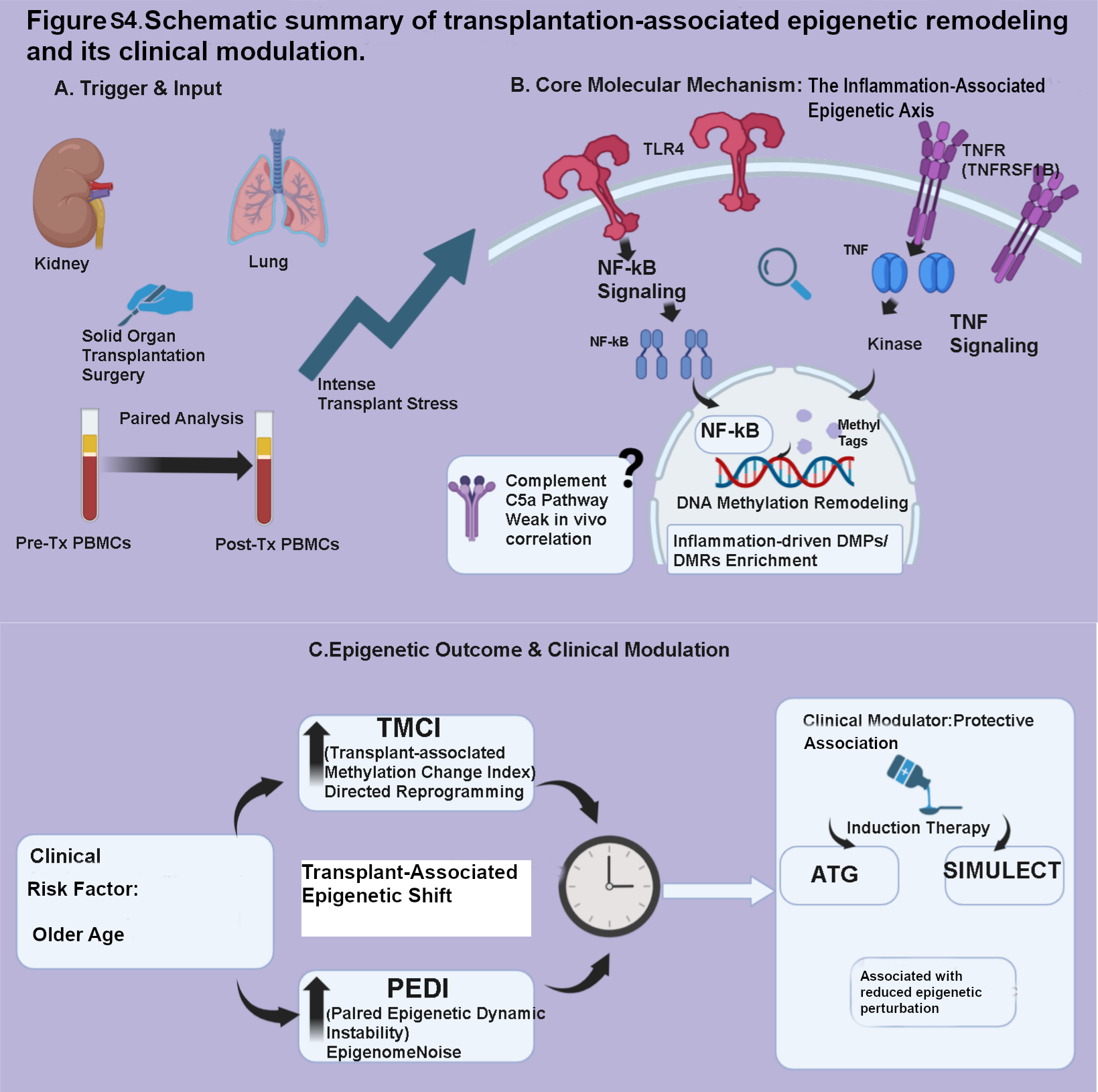

### Figure S5

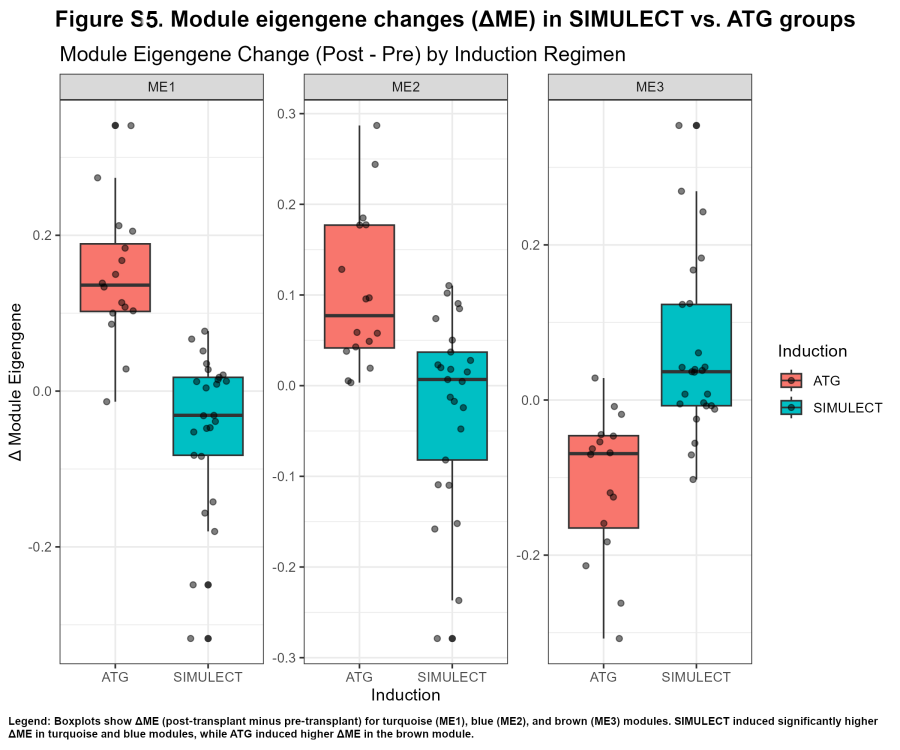

### Figure S6

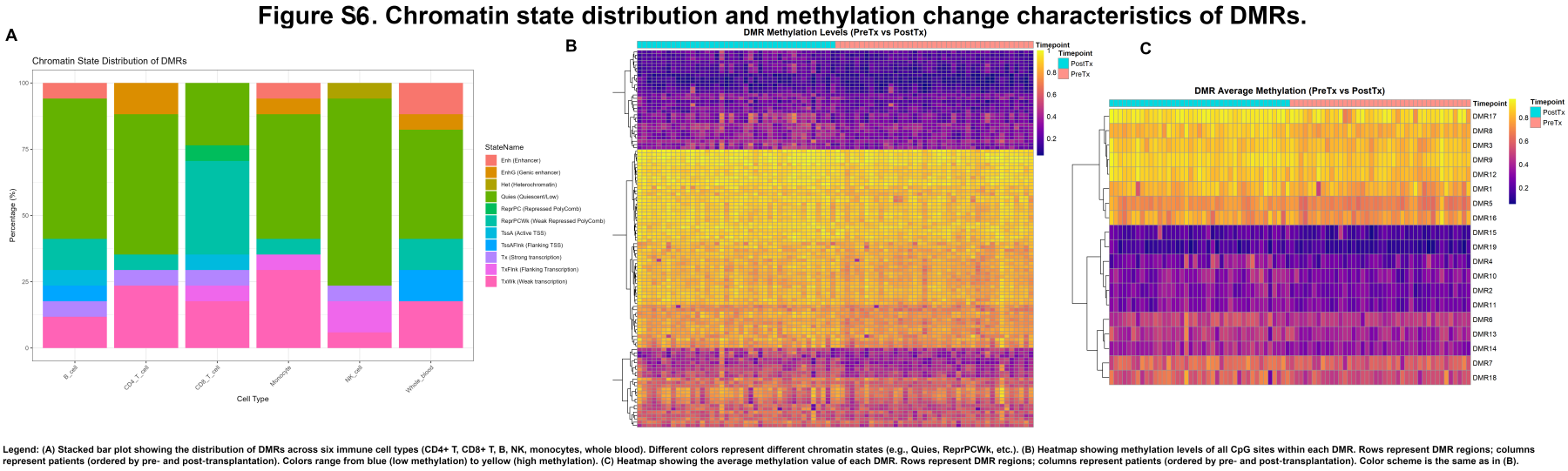

### Figure S7

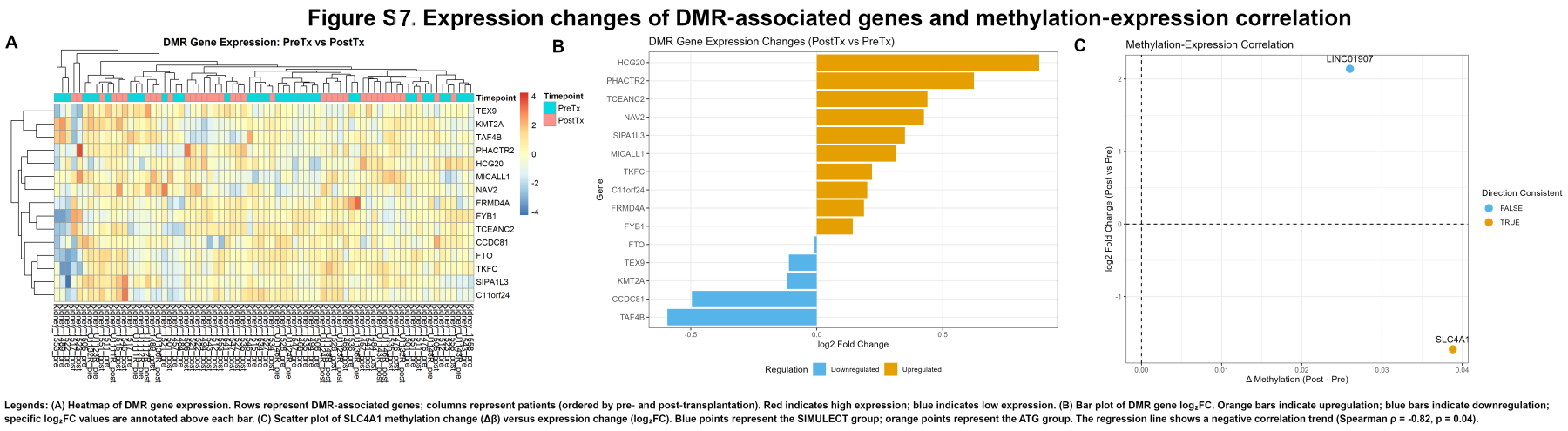

### Figure S8

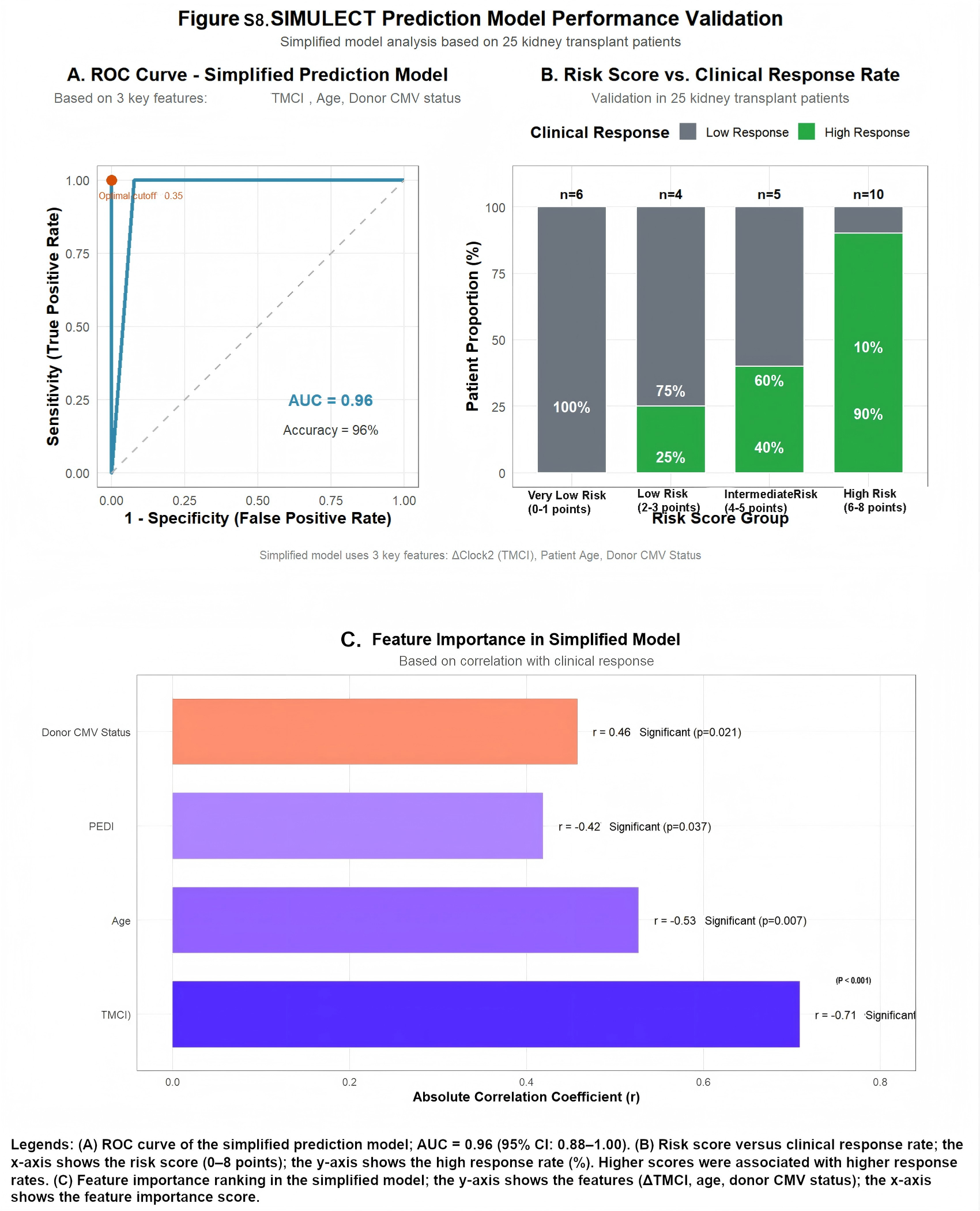
