## Supplementary material for "DNA Methylation Changes in Peripheral Blood After Kidney Transplantation: Associations with Induction Regimen and Recipient Age": Table S1

**Table 1. Basic Characteristics of the Kidney and Lung Transplant Cohorts**

| Variables | Kidney Transplant Cohort (n=41) | Lung Transplant Cohort (n=7) |
| --- | --- | --- |
| Age (year)，Mean ± SD | 49.3 ± 12.5 | 53.1 ± 10.8 |
| Sex，n (%) |  |  |
| Male | 25 (61.0%) | 4 (57.1%) |
| Female | 16 (39.0%) | 3 (42.9%) |
| Race，n (%) |  |  |
| White | 16 (39.0%) | 5 (71.4%) |
| BLack | 9 (22.0%) | 1 (14.3%) |
| Asian/other | 16 (39.0%) | 1 (14.3%) |
| Induction Therapy Regimen,  n (%) |  |  |
| ATG | 16 (39.0%) | Missing Data |
| SIMULECT | 25 (61.0%*） | Missing Data |
| CMV Serostatus (Recipient Positive), n (%) | 31 (75.6%) | 6 (85.7%) |

Note: Some clinical variables were missing in the lung transplant cohort. SD: Standard Deviation.
